# Stimulus-dependent hypertrophic induction of induced pluripotent stem cell derived cardiomyocytes to mimic human health and disease

**DOI:** 10.64898/2026.12.16.774389

**Authors:** Ana Garcia Canales, Marjorie M. Chimienti, Julia Krause, Betina Bonnichsen, Alexander V. Nielsen, Julian C. Bachmann, Sebastien Benquet, Kate M. Herum, Ross C. Bretherton

## Abstract

Hypertrophy of cardiomyocytes (CM) is a fundamental response to increased cardiac load, both under physiological and pathological conditions. Prolonged pathological hypertrophy leads to decompensation, and ultimately, progression to heart failure (HF). Modeling this process *in vitro* using human induced pluripotent stem cell derived cardiomyocytes (iPSC-CMs) can offer improved translatability and relevance to human patients over preclinical animal models, yet a systematic comparison of different hypertrophic stimuli in these models has not yet been performed. To evoke different modes of cardiac hypertrophy, iPSC-CMs and cardiac spheroids were exposed to various neurohumoral and growth-factor stimuli, including endothelin-1 (ET-1), phenylephrine (PE), insulin-like growth factor 1 (IGF-1), norepinephrine (NOR) and transforming growth factor beta-1 (TGF-β1) for 24 or 48 hours. Cellular hypertrophy, ROS generation, and actin organization were measured by high-content imaging and linked to the cellular transcriptome using RNA sequencing (RNAseq). The stimuli induced comparable cell enlargement, but divergent oxidative stress, actin alignment, chronotropic, secretory, and transcriptional responses. Using RNA sequencing to identify conserved and divergent molecular fingerprints of hypertrophy, we identified the differentially expressed gene Follistatin-like 3 (FSTL3), a known mediator of cardiac hypertrophy and myocardial fibrosis. Further mechanistic investigation using siRNA-mediated knockdown demonstrated that FSTL3 suppression significantly attenuated the hypertrophic phenotype. These findings highlight the utility of iPSC-CMs and cardiac spheroids as robust *in vitro* models for studying cardiac hypertrophy and identify FSTL3 as a potential biomarker and important mediator of maladaptive cardiac remodeling.

## Introduction

Structural remodeling of the myocardium is driven by changes in cardiomyocyte size, extracellular-matrix composition, and gene-expression patterns, and may occur as either adaptive physiological growth or maladaptive pathological hypertrophy [1, 2]. Physiological hypertrophy, such as that induced by exercise or pregnancy, is thought to be driven by growth-factor signaling through pathways such as IGF-1/PI3K-AKT-mTOR, supporting cardiomyocyte growth while largely preserving contractile function [3-6]. In contrast, pathological hypertrophy is typically underpinned by sustained neurohumoral activation via catecholamines and endothelin 1 (ET-1) signaling through G-protein-coupled receptors, which activate Ca2+-dependent, calcineurin-NFAT, MAPK, and other pro-hypertrophic pathways [7-10]. These responses are often accompanied by reactivation of a fetal gene program, including skeletal α-actin, β-myosin heavy chain, and natriuretic peptides including ANP and BNP as widely used markers of cardiac stress and adverse remodeling [9, 11-15].

Multiple signaling pathways contribute to the initiation and progression of hypertrophy. Adrenergic agonists such as phenylephrine and norepinephrine activate MAPK and PI3K-AKT signaling cascades, although their receptor-level mechanisms differ and may engage distinct α- and β- adrenergic responses [16-19]. TGF-β signaling also contributes to cardiac hypertrophy and fibrotic remodeling through canonical Smad-dependent and non-canonical pathways [20].Thus, hypertrophic remodeling reflects the convergence of several partially overlapping pathways, including calcineurin-NFAT, MAPK, PI3K-AKT, TGF-β, and activin/follistatin-family signaling.

Persistent activation of these pathways leads to maladaptive remodeling, contractile dysfunction, and eventual progression to heart failure [1, 7]. Much of the preclinical understanding of cardiac hypertrophy has been derived from animal models, which remain valuable but may not fully reproduce human cardiac biology because of species-differences in stress responses, electrophysiology, and ion-channel expression [21].

Human induced pluripotent stem cell-derived cardiomyocytes (iPSC-CMs) provide a complementary platform for modeling cardiac hypertrophy in a human cellular context, and prior studies have shown that stimuli such as ET-1 and PE can induce hypertrophic phenotypes in these cells [22, 23].

Despite extensive knowledge of individual hypertrophic pathways, direct comparisons of multiple physiological and pathological stimuli within the same human *in vitro* system remain limited. Here, we use 2D iPSC-CM cultures and 3D cardiac spheroids to compare hypertrophy induced by ET-1, PE, NOR, IGF-1, and TGF-β1. By combining imaging, functional, biomarker, and RNAseq readouts, we define shared and stimulus specific mechanisms of cardiomyocyte hypertrophy in human-relevant models of cardiac remodeling.

## Materials and Methods

### Culture of iPSC-CMs

iPSC-CMs were obtained from FUJIFILM Cellular Dynamics, Inc. (FCDI) (iCell^2^ Cardiomyocytes, donor 01434, cat. C1016). One vial containing 5 x 10^6^ cardiomyocytes was thawed using a ThawStar CFT2 (Biolife Solutions) and resuspended in CM maintenance medium consisting of RPMI1640 (cat. 21875-034, Gibco) supplemented with 1X B27 plus insulin (cat. 17504, Life Technologies), 215μg/mL L-ascorbic acid 2-phosphate (cat. A8960, Sigma-Aldrich), 1x Pen/Strep (cat.15140-122, Gibco), and 10µM ROCK inhibitor (Y-27632, cat. Y0503, Sigma-Aldrich). Following resuspension, cells were centrifuged at 200xg for 5 minutes, resuspended in 5mL maintenance medium, then plated on a T-25 flask precoated with 10 µg/ml Biolaminin 521 diluted in PBS containing calcium and magnesium (cat. LN521, BioLamina). Cells were incubated at 37°C with 5% CO_2_ for 24 hours and then culture medium was replaced with fresh CM maintenance medium without ROCK inhibitor. After an additional 72 hours of culture, cells were detached using Cardiomyocyte Dissociation Kit (cat. 05025, Stem Cell Technologies) and replated at a concentration of 2 x 10^4^ cells per well, in 100 µL medium, on a 96-well imaging plate (PhenoPlates™, part. 6055302, Revvity), using 1.8 μg/mL iMatrix 511 (cat. T303, Takara) as a plating supplement to facilitate cell attachment. Cells were kept in culture in CM maintenance medium supplemented with 10 µM ROCK inhibitor for 24 hours before the CM maintenance medium was refreshed. Cells recovered on the imaging plate for 48 hours before treatment.

### Hypertrophic Induction in 2D iPSC-CMs

To induce hypertrophy, medium was replaced with CM maintenance medium containing various hypertrophic stimuli for 24 or 48 hours as indicated per experiment. One single stimulus was used per group, including 1 nM ET-1 (cat. 1160, R&D Systems), 10 µM PE (cat. P6126, Sigma-Aldrich), 5 µM NOR (cat. A0937, Sigma-Aldrich), 20 ng/mL IGF-1 (cat. I3769, Sigma-Aldrich) and 5 ng/mL TGF-β1 (cat. rcyc-htgfb1, InvivoGen). All treatments and the vehicle control were prepared immediately before use and normalized to the same final DMSO concentration (0.1%).

### Live Cell Imaging and Harvest

Following stimulation, supernatants were collected for ELISA, then cells were incubated with 100 μL live-cell staining solutions in DPBS +/+ (cat. 14040-174, GIBCO) at 37°C with 5% CO_2_ for 30 minutes. Cells were stained with 10 μg/mL Hoechst 33342 (cat.H3570, Thermo Fisher), 1X CellMask Green Plasma Membrane Stain (cat.C37608, Thermo Fisher Scientific), 1X CellMask Orange Actin Tracking Stain (cat. A57244, Thermo Fisher Scientific) and 1X CellROX Deep Red Reagent (cat. C10422, Thermo Fisher Scientific). After the incubation, the staining solutions were removed, and replaced with fresh DPBS +/+ for high-content imaging using an Operetta CLS High-Content Analysis System (part. HH16000020, Revvity). Cells were imaged confocally with a 40x water objective under temperature and CO2 control (37°C, 5%), and with identical image acquisition settings used between groups for each experiment. Immediately after imaging, cells were washed once with DPBS -/-, and after removing any supernatant from the wells the plate was snap frozen on dry ice and stored at -80°C prior to RNA extraction.

### Imaging Analysis and Quantification

Cell area measurements were performed using a customized automated analysis in Harmony software, with the cellular plasma membrane serving as a reference to determine the mean cell area per well. The analysis first identifies the nuclei and expands segmentation to the cell boundary based on the CellMask Plasma Membrane stain. Once the cells are identified, cellular ROS was quantified based on the mean intensity of CellROX dye across cells per well. Actin filament alignment was quantified using the OrientationJ Java plugin for ImageJ/Fiji (ImageJ bundled with 64-bit Java 8). In this analysis, the coherency value indicates the degree to which local features are oriented: coherency is 1 when the local structure has one dominant orientation and 0 if the image is isotropic in the analysed ROI [24].

### NT-proBNP, NT-proANP and Pro-Collagen ELISA

Conditioned media was collected for both 2D CMs and 3D cardiac spheroids after the stimulations and stored at -20°C for subsequent analysis. Human NT-proBNP and NT-proANP were measured in 10-fold diluted supernatant samples by ELISA (cats. Ab263877 and Ab245705, Abcam), according to manufacturer instructions. Human Pro-Collagen I alpha 1 was measured only for cardiac spheroids in 30-fold diluted supernatants by ELISA (Ab210966, Abcam). In both cases, 450 nm absorbance was measured using a SpectraMax 190 Microplate Reader (Molecular Devices).

### RNA Isolation and Quantitative Real-Time Polymerase Chain Reaction

Total RNA per well was isolated using a Biomek i7 Automated Liquid Handling Workstation (Beckman Coulter), the RNAdvance Cell V2 Total RNA Isolation Kit (cat. A47943, Beckman Coulter) and an RNase-free DNase set (cat.79254, Qiagen) following manufacturer’s instructions. The quantity and quality of the extracted RNA were assessed by UV spectrophotometry using a NanoDrop ND-8000 (Thermo Fisher Scientific). Following isolation, 80 ng of RNA was reverse transcribed to cDNA using the iScript™ cDNA Synthesis Kit (cat. 1708891, Bio-Rad). qPCR was then performed on diluted cDNA (final concentration of 1ng/ul) with TaqMan Fast Advanced Master Mix (cat. 4444557, Thermo Fisher Scientific) and TaqMan Gene Expression Assays (Table 1) on a QuantStudio 12K Flex Real-Time PCR System (Thermo Fisher Scientific) with the manufacturer-provided fast thermocycling protocol. Relative mRNA levels, normalized to housekeeping genes (RPLP0 and B2M), were quantified relative to the control using the 2^-ΔΔCt^ method [25].

**Table 1.**
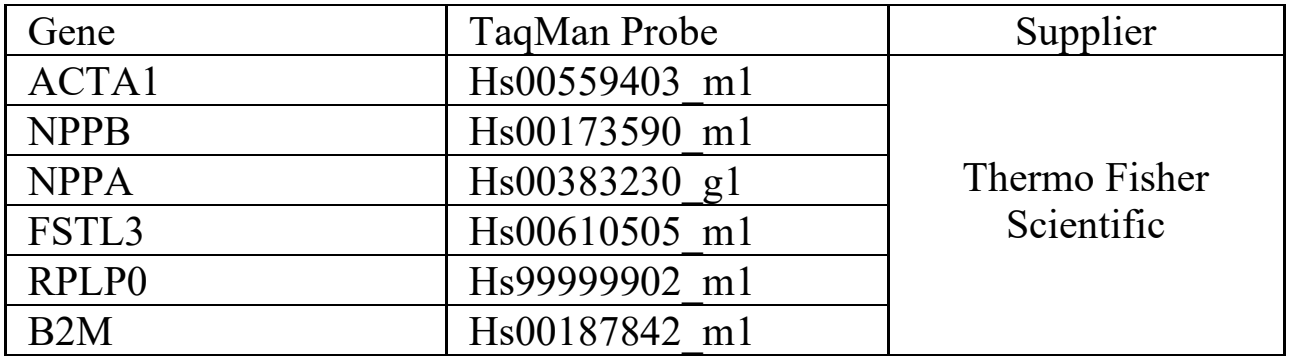
TaqMan gene expression assays.

| Gene | TaqMan Probe | Supplier |
|---|---|---|
| ACTA1 | Hs00559403_m1 | Thermo Fisher Scientific |
| NPPB | Hs00173590_m1 |  |
| NPPA | Hs00383230_g1 |  |
| FSTL3 | Hs00610505_m1 |  |
| RPLP0 | Hs99999902_m1 |  |
| B2M | Hs00187842_m1 |  |

### RNA sequencing and analysis

For this analysis, the same previously described cell culture and RNA isolation protocols were followed with the following modifications: iPSC-CMs were seeded at a concentration of 1×10^5^ cells per well on a 24-well flat bottom plate (Corning^®^ Costar^®^ TC-Treated, cat. #CLS3527, Sigma-Aldrich) and stimulated for 24 hours before harvest on the 6^th^ day of culture. Following RNA isolation, library preparation, polyA enrichment, and stranded RNA sequencing was performed at Eurofins Genomics (Ebersberg, DE) with 150bp paired end reads to a depth of 30 million total reads per sample. Reads were then trimmed, quality verified [26], and aligned to the human Hg38 reference genome using STAR [27], within the nf-core/rnaseq v3.15.0 pipeline [28, 29]. Gene count normalization and differential expression analysis were performed using DESeq2 within the nf-core/differentialabundance v1.4.0 pipeline [30, 31]. Genes with an adjusted p value < 0.05 and absolute log2FC > 0.5 were considered significantly differentially expressed. Gene overrepresentation analysis was performed with G:Profiler2 to identify enriched pathways in each differential gene set [32].

### Follistatin-like 3 (FSTL3) silencing

On day 7 of culture, iPSC-CMs were transfected with a pool of four human small interfering RNA (siRNA) targeting Follistatin-like 3 (FSTL3) (cat. L-012098-00-0005, Dharmacon). Transfection was accomplished using Lipofectamine RNAiMAX reagent (cat. 13778075, Invitrogen) according to the manufacturer’s instructions, with a final siRNA concentration of 10 nM, except where otherwise stated. After 24 hours, the medium was replaced with CM maintenance medium and 48 hours later, iPSC-CM were incubated with 1nM ET-1 and/or 5 ng/mL TGF-β1 for 24 hours prior to live cell-imaging and cell harvest.

### Cardiac Spheroid Generation and Culture

iPSC-CMs were thawed and plated in a T-25 flask as previously described. On the same day, human ventricular cardiac fibroblast (NHCF-V) (cat. CC-2904, Lonza) were thawed and resuspended in FGM^®^-2 Fibroblast Growth Medium (cat. CC-3132, Lonza) and seeded in a T-75 flask, followed by a media change 24 hours later. The two different cell lines were maintained in culture at 37°C, 5% CO2 for 4 days prior to spheroid generation. On day 4 of culture, iPSC-CMs were detached using CM dissociation kit as previously described and NHCF-Vs were detached using TrypLE Express 1X (cat. 12604013, Thermo Fisher Scientific) for 5 minutes at 37 °C. The detached cells were combined at a ratio of 70% CM, and 30% NHCF-V and resuspended in Cardiomyocyte Maintenance Medium supplemented with rock inhibitor as previously mentioned. 1 x 10^4^ cells in 80 µL media were transferred to a V-bottom 96-well plate (Akura™ 96 Spheroid Microplate, InSphero), aggregated by centrifugation for 5 minutes at 200 x g, then transferred to the incubator for culture at 37 °C, 5% CO2. After 24 hours in culture, media was replaced with 100 μL iCell Cardiomyocytes Maintenance Medium (cat.M1003, FCDI). Spheroids were kept in culture for 14 days before treatment, with the medium refreshed every 48 hours. On day 14, cardiac spheroids were exposed to each stimulus (ET-1, PE, NOR, IGF-1 and TGF-β1) for 48 hours, refreshing them at 24 hours, using the same concentrations as previously mentioned. All stimuli and vehicle controls were normalized with the respective DMSO quantity.

Brightfield videos of spheroid contraction were acquired at baseline (pre-treatment), 24 h and 48 h on an Operetta CLS Imager (5X Objective, 37 °C, 5% CO_2_, 30 min equilibration) at 35 frames s^-1^ for a total of 900 frames (25.7s). For each video the spheroid was segmented on the first frame with SAM2 [33]. Dense optical flow between consecutive frames was computed with the Farnebäck algorithm (OpenCV 4.11.0.86) [34], pyramid scale 0.5, 3 levels, 15 px window, 3 iterations, poly_n 5, poly_σ 1.2), temporally smoothed with a ∼0.16 s moving average, and the summed flow magnitude within the mask was used as the motion trace. Beat frequency was determined as the dominant peak of a low-frequency-weighted Fast Fourier Transform (FFT) of the trace. Code is available at [35].

### Immunofluorescence Staining in Cardiac Spheroids

Following video acquisition for endpoint analysis, cardiac spheroids were fixed with 4% paraformaldehyde (PFA, AMPLIQON) for 20 minutes, permeabilized with 0.5% Triton X-100 (Sigma Aldrich) in DPBS -/- (cat.14190-094, GIBCO) for 1 hour at room temperature (RT) and blocked with 2% BSA for 3 hours in DPBS -/-. Samples were incubated overnight at 4°C with primary antibodies (Table 2) in DPBS -/- containing 0.2% TritonX-100 and 2% BSA. The following day, samples were washed thrice with DPBS -/- (30-60 min per wash at RT). Secondary antibodies (Table 2) were then added after washing and incubated in DPBS -/- containing 0.2% TritonX-100 and 2% BSA at 4°C in the dark. The next day, following 3 additional washes with DPBS -/- (30-60 min per wash at RT), cardiac spheroids were stained with Hoechst 1000X for 30 min at RT before being transferred to a 384-well imaging plate (PhenoPlates™, part. 6057328, Revvity). Confocal Imaging was performed using the Operetta CLS High-Content Analysis System with 20x water magnification objective.

**Table 2.** Primary and secondary antibodies.

| **Primary Antibody** | **Dilution** | **Species** | **Ref. #** | **Supplier** |
|---|---|---|---|---|
| Alpha-actinin, sarcomeric | 1/50 | Mouse | ab9465 | Abcam |
| Anti-Vimentin | 1/50 | Rabbit | ab92547 | Abcam |
| **Secondary Antibody** |  |  |  |  |
| Alexa 488 | 1/1000 | Mouse | A21202 | Thermo Fisher Scientific |
| Alexa 647 | 1/1000 | Rabbit | A31573 |  |

### Quantification of Morphological Responses in Immunofluorescence Staining

Immunofluorescence images were analyzed using ImageJ/Fiji (ImageJ bundled with 64-bit Java 8) to quantify the mean fluorescence intensity per channel. For each antibody, the signal intensity was measured across the full z-stack of each spheroid, with the mean intensity value representing the mean channel-specific fluorescence per image. To measure relative vimentin intensity while accounting for variability in organoid size and cell density, fluorescence intensities were normalized to the sarcomeric α-actinin signal (cardiomyocyte marker).

### Statistical Analysis

The precise numbers of biological and technical replicates, along with the exact sample sizes for each experiment, are detailed within their corresponding figure legends. Statistical analyses were performed using either GraphPad Prism version 10.0.3 or Microsoft Excel. The specific statistical tests applied, and any adjustments made for multiple comparisons are also noted in the relevant legends. Direct annotations within the figure panels indicate the statistical comparisons.

### Data availability

The authors declare that all supporting data are available within the article and its Supplemental Material.

## Results

### Effect of Diverse Hypertrophic Stimuli on iPSC-CM Morphology and Gene Expression

To investigate divergent pathways of hypertrophy in iPSC-CMs, we selected five stimuli affecting distinct yet overlapping pathways known to drive physiological and/or pathological hypertrophy in cardiomyocytes **(Figure 1A)**. To quantify cellular hypertrophy, we implemented a high-content imaging assay for cell size, sarcomere organization, reactive oxygen species generation, followed by subsequent harvest for RT-qPCR and RNA sequencing (RNAseq)-based interrogation of the hypertrophic gene program (**Figure 1B**). Representative images of stained iPSC-CMs treated with the five stimuli for 48 hours illustrated relatively consistent hypertrophy between stimuli, but with variable alterations to sarcomere organization and intracellular ROS (**Figure 1C**). Quantitatively, all stimuli produced a statistically significant 20% increase in cellular area, with a similar magnitude of increase between treatments (**Figure 1D**). Among the five stimuli, only Endothelin 1 (ET-1) consistently increased the intensity of the CellROX signal by 16%, indicating increased intracellular oxidative stress (**Figure S1A-B**). Actin staining highlighted altered sarcomere alignment between stimuli (**Figure S1C)**. Specifically, ET-1, phenylephrine (PE), and norepinephrine (NOR) caused an increase in sarcomere alignment as measured by a significant increase in orientational coherency compared to controls, whereas insulin like growth factor 1 (IGF-1), and transforming growth factor beta 1 (TGF-β1) did not elicit an increase in actin/sarcomere orientational coherency (**Figure S1D**).

**Figure 1.**
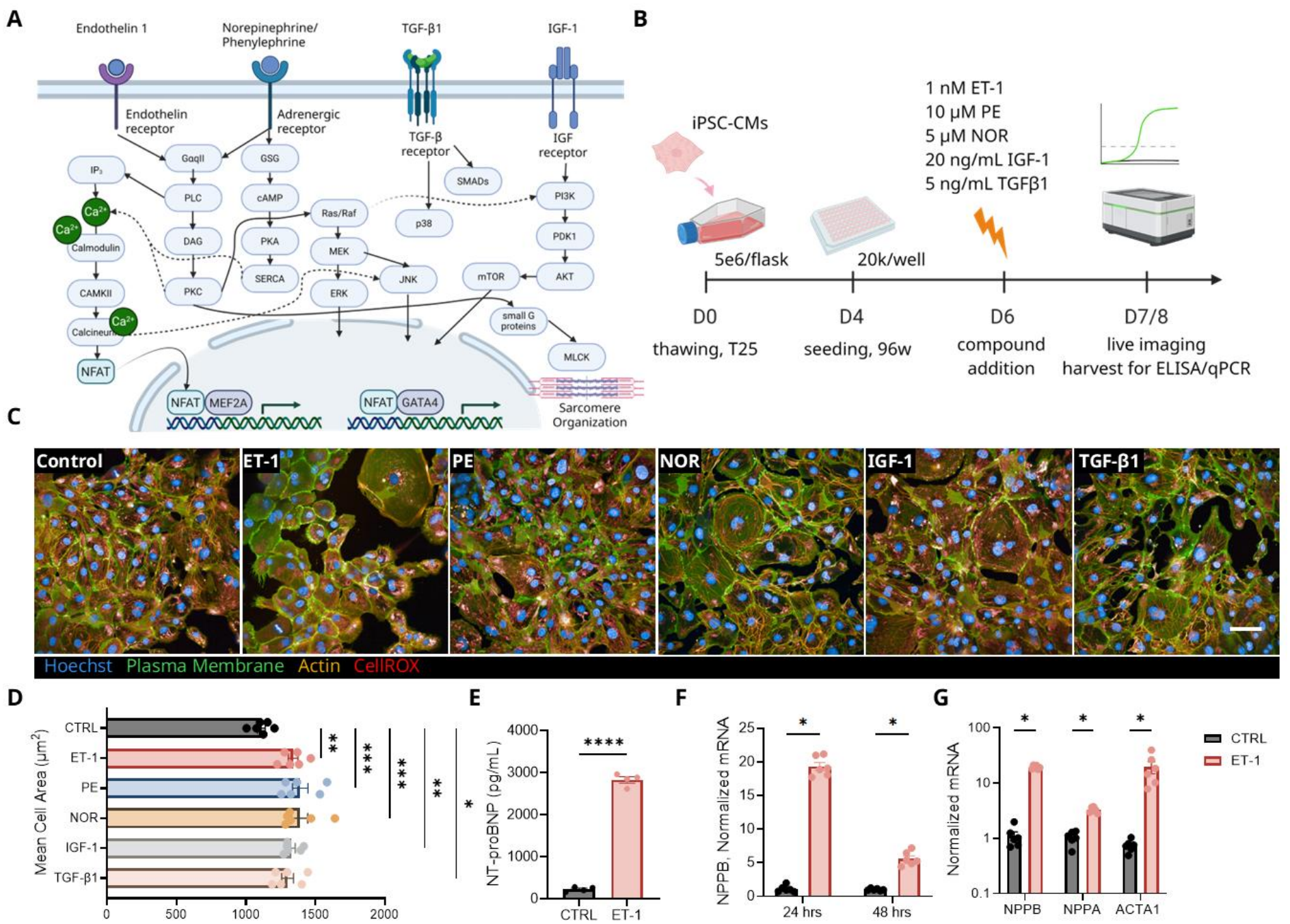
Stimulus-induced iPSC-CM hypertrophy and stress signature in 2D *in vitro* culture. **A**. Schematic of signaling pathways implicated in cardiac hypertrophy, showing crosstalk and integration of various pathways originating from stimulus-specific receptors. **B**. Experimental design and timeline, in which iPSC-CM were exposed to hypertrophic stimuli for 24 or 48 hours and assessed for changes in cell size, sarcomere organization, cellROX deep red intensity and stress biomarkers. **C**. Representative images from high-content imaging of iPSC-CMs stained for cell plasma membrane (green), actin (orange), CellROX (red) and nuclei (blue) following 48 hours treatment with 5 different stimuli; endothelin 1 (ET-1), phenylephrine (PE), norepinephrine (NOR), insulin-like growth factor (IGF-1) and transforming growth factor beta-1 (TGF-β1). Scale bar is 50 μm. **D**. Quantification of the mean cell area per well after 48 hours treatment with the 5 stimuli (n= 6 wells). **E**. Secreted NT-proBNP protein after ET-1 treatment, measured by ELISA (n=4 wells). **F**. RT-qPCR for NPPB at 24- and 48-hours following ET-1 stimulation, normalized to housekeeping genes and vehicle control group by ΔΔCT method (n=6 wells). **G**. Expression of hypertrophy associated genes by RT-qPCR after 24 hours treatment, normalized to housekeeping genes (RPLP0 and B2M) and the unstimulated control group by ΔΔCT method. (n=6 wells). *Panels D, F, G: one-way ANOVA with Dunnett’s post-hoc; panel E: unpaired T-test. Data represented as mean ± SEM; *p<0*.*05, **p<0*.*01, ***p<0*.*001, ****p<0*.*0001*.

To complement the imaging-based readouts, protein biomarker secretion and gene expression were also assayed by ELISA and RT-qPCR, respectively. Among the five stimuli, only ET-1 elicited a significant increase to the clinically relevant heart failure biomarker N-terminal pro-B-type natriuretic peptide (NT-proBNP) in the assay supernatant after 48 hours of treatment (**Figure 1E**). Time course RT-qPCR for the coding gene, NPPB, revealed that the observed increase in NT-proBNP was consistent with an earlier spike in NPPB gene expression (**Figure 1F**). Therefore, 24 hours was selected as an earlier timepoint to dissect gene expression changes. At this timepoint, ET-1 produced robust increases to NPPB, NPPA, and ACTA1 (17-, 3-and 26-fold change respectively) (**Figure 1G**). Together, these data show that although all five stimuli induced comparable increases in iPSC-CM area, only ET-1 produced a robust canonical cardiac stress biomarker response, while ET-1, PE, and NOR selectively increased actin orientational coherency. Therefore, we performed RNAseq after 24 hours of stimulation with ET-1, PE, NOR, IGF-1, or TGF-β1, hypothesizing that hypertrophy may be driven by distinct transcriptional programs for each stimulus (**Table S1)**.

Principal component analysis of the RNAseq data revealed that ET-1 and TGF-β1 separated most strongly from vehicle controls across the first and second principal components (PC1, 38.2% explained variance; PC2, 30.1% explained variance), indicating that these two stimuli produced the largest transcriptome shifts (**Figure 2A**). Interestingly, the α1-adrenergic agonist PE and mixed adrenergic agonist NOR clustered closely on PC1/PC2, whereas on PC3 (9.8% explained variance) the two stimuli distinguished from each other. In contrast to other stimuli, IGF-1 treated samples clustered closely with controls on the first three principal components.

**Figure 2.**
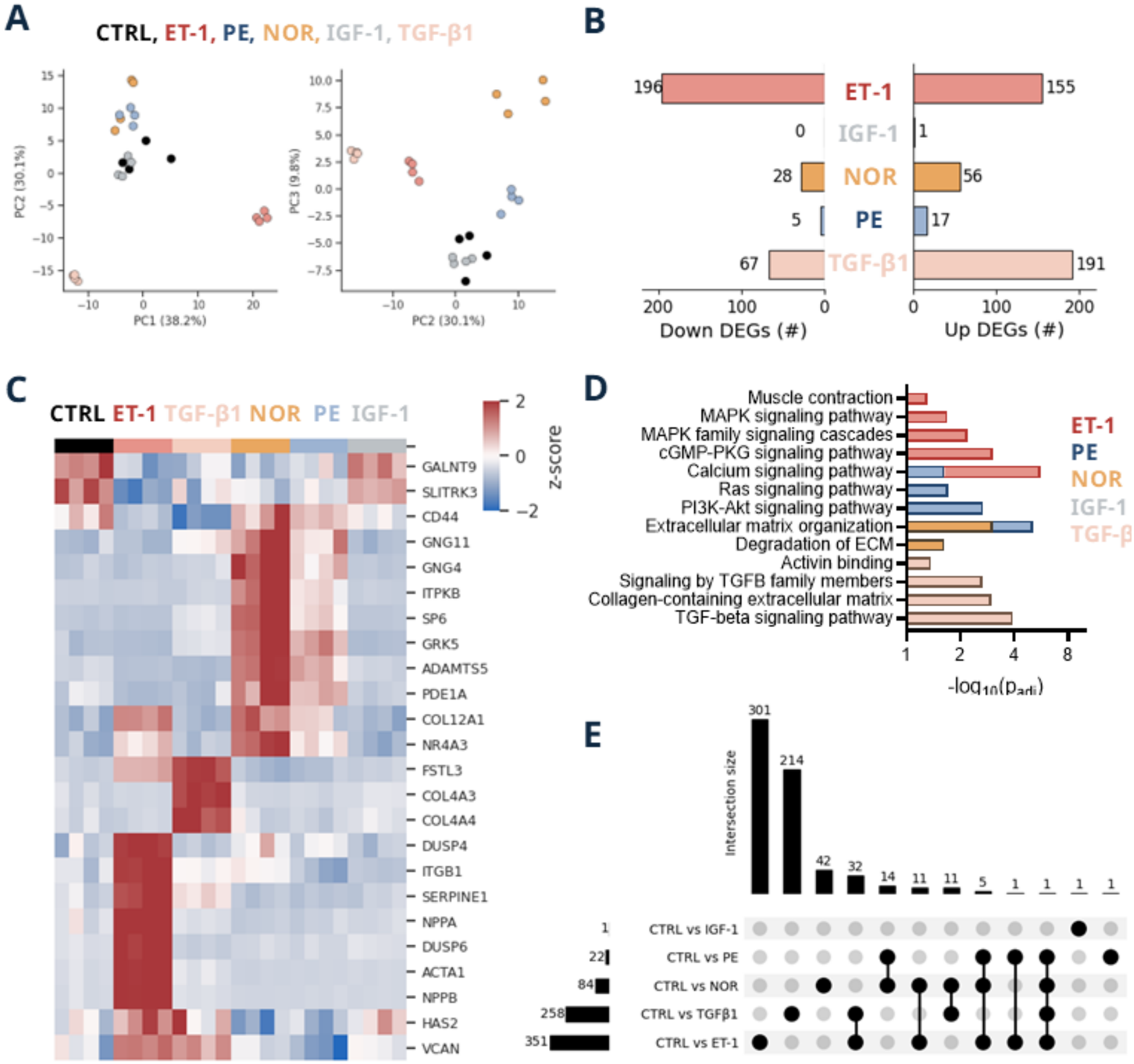
Stimulus-specific transcriptomic signatures of iPSC-CMs in 2D *in vitro* culture. **A**. Principal component analysis of RNA sequencing data from iPSC-CMs treated for 24 hours with vehicle control, ET-1, PE, NOR, IGF-1, and TGF-β1. Each point represents an individual sample and is colour-coded by treatment condition. The left panel shows the projection of the samples onto PC1 versus PC2 and the right panel the projection onto PC2 versus PC3, with the percentage of total variance explained indicated on each axis. (n=4 replicates/condition) **B**. Number of significantly upregulated and downregulated differentially expressed genes per stimulus relative to vehicle control after 24-hour treatment. **C**. Curated heatmap of selected differentially expressed genes for the five stimuli relative to vehicle control, with Z-score row-scaled expression (scale range −2 to 2) shown. **D**. Overrepresentation analysis (enriched KEGG functional terms and pathways) of the DEG sets per stimulus, ranked by −log_10_(adjusted p value) to vehicle control and colour-coded by treatment. **E**. UpSet plot showing the intersections of DEG sets across stimuli. Set size bars (left) indicate the total number of DEGs per comparison and vertical bars indicate the size of each intersection with connected dots marking the comparisons that share a given gene set. *Differential expression analysis was performed using DESeq2; genes with an adjusted p value < 0*.*05 and* |*log2FC*| *> 0*.*5 were considered significantly differentially expressed. Gene overrepresentation analysis was performed with g:Profiler*.

Consistent with the PCA, ET-1 and TGF-β1 produced the largest numbers of differentially expressed genes (DEGs, **Figure 2B**): ET-1 treatment was associated with 155 upregulated and 196 downregulated DEGs, while TGF-β1 showed 191 upregulated and 67 downregulated DEGs (**Tables S2-3)**. NOR produced a more moderate response (56 up, 28 down), whereas PE produced a very modest transcriptional response (17 up, 5 down) (**Tables S4-5**). At the defined significance threshold, IGF-1 produced a single upregulated gene (ENSG00000257767) coding for a novel protein, consistent with the interpretation that IGF-1 mediated hypertrophy is not accompanied by a broad transcriptional stress program at this timepoint (**Table S6)**.

To visualize selected genes contributing to these stimulus-specific states, we generated a curated heatmap containing canonical stress markers, adrenergic-response candidates, extracellular matrix (ECM) remodeling genes, and DEGs with overlap between multiple stimuli (**Figure 2C**). As shown previously by qPCR, ET-1 selectively induced the canonical cardiac stress-marker module, including NPPB, NPPA, and ACTA1, which were confirmed by RNAseq (**Figure S2A**). Additional ET-1-associated MAPK and stress-response genes included DUSP4, DUSP6, and SERPINE1 (**Figure 2C)**. To further validate the previous and recently identified biomarkers from ET-1 stimulation, we compared specific up and down-regulated DEGs with a study that used an *in vitro* RNA seq analysis from ET-1-induced cardiac hypertrophy in human iPSC-CMs with the aim of biomarker identification and pathway analysis for cardiac hypertrophy [22]. Key biomarkers from our ET-1 treated cardiomyocytes were regulated concordantly in the 24-hour dataset from the referenced study, including upregulation of NPPB, NPPA, DUSP6, DUSP4, and SERPINE1, and downregulation of GRM1 and MAP2K6 (**Figure S2C**) [22].

PE and NOR shared induction of an adrenergic/GPCR-associated module including ITPKB, PDE1A, GNG4, and SP6, with generally larger fold changes with NOR relative to PE (**Figures 2C, S2B)**. NOR also uniquely regulated additional downstream response genes including GRK5, GNG11, and NR4A3, consistent with broader receptor engagement by NOR compared to PE.

The transcriptomics data also revealed divergent ECM-associated transcriptional states (**Figure 2C**). ADAMTS5 was upregulated by PE and NOR but downregulated by ET-1 and TGF-β1, suggesting opposing regulation of matrix-turnover pathways. In contrast, VCAN and HAS2 were selectively induced by ET-1 and TGF-β1, while CD44 was downregulated by the same stimuli, indicative of a transcriptional shift in expression of both proteoglycans and their receptors. COL12A1 was induced by ET-1, PE, and NOR, whereas COL4A3 and COL4A4 were most closely associated with TGF-β1 treatment. Finally, SLITRK3 and GALNT9 were downregulated across several stimuli, suggesting a shared repression of cell-surface adhesion/glycosylation-associated transcripts during stress-associated remodeling.

Pathway enrichment analysis on the differentially expressed gene sets revealed overlapping, but distinct pathway annotations for each stimulus (**Figure 2D)**. Specifically, ET-1 DEGs were enriched for calcium signaling, MAPK signaling, and muscle contraction. Despite the relatively low DEG set with PE treatment, enrichment analysis suggested calcium signaling,Ras/PI3K/Akt-associated terms, together with extracellular matrix organization. NOR shared enrichment for extracellular matrix organization with PE, but was uniquely enriched for ECM degradation terms. Consistent with the applied stimulus, TGF-β1 treatment enriched for TGF-β and activin signaling pathways.

DEGs across stimuli were further scrutinized for overlap between stimuli, visualized by an UpSet plot **(Figure 2E**). Consistent with their close positioning on PCA, PE and NOR shared a substantial fraction of PE-regulated genes, with 20 of the 22 PE-regulated DEGs also differentially expressed after NOR stimulation. Despite producing large and distinct global transcriptional shifts, ET-1 and TGF-β1 also shared a smaller set of conserved DEGs, with FSTL3 emerging as a notable shared upregulated candidate. Together, these data demonstrate that iPSC-CM hypertrophy can arise from distinct transcriptional states.

### FSTL3 knockdown attenuates ET-1 induced iPSC-CM hypertrophy and stress signaling

Overlap analysis identified the follistatin signaling family member FSTL3 as a shared transcriptional response to ET-1 and TGF-β1, with approximately twofold upregulation in response to each stimulus. Because FSTL3 has been implicated in cardiac remodeling [36, 37], we prioritized this candidate for functional testing by siRNA-mediated knockdown (**Figure 3A**). RT-qPCR confirmed that FSTL3 gene expression was significantly increased by ET-1 and TGF-β1 treatment (**Figure 3B)**. Transfection with pooled FSTL3-targeted siRNA produced robust target knockdown, reducing gene expression by 89% (10nM concentration) under basal conditions and maintaining strong suppression under ET-1 and TGF-β1 and the combination of both treatments (combo), with 95%, 93% and 90% knockdown, respectively (**Figure 3B**). These data confirmed both stimulus-induced FSTL3 regulation, and siRNA-mediated target suppression.

**Figure 3.**
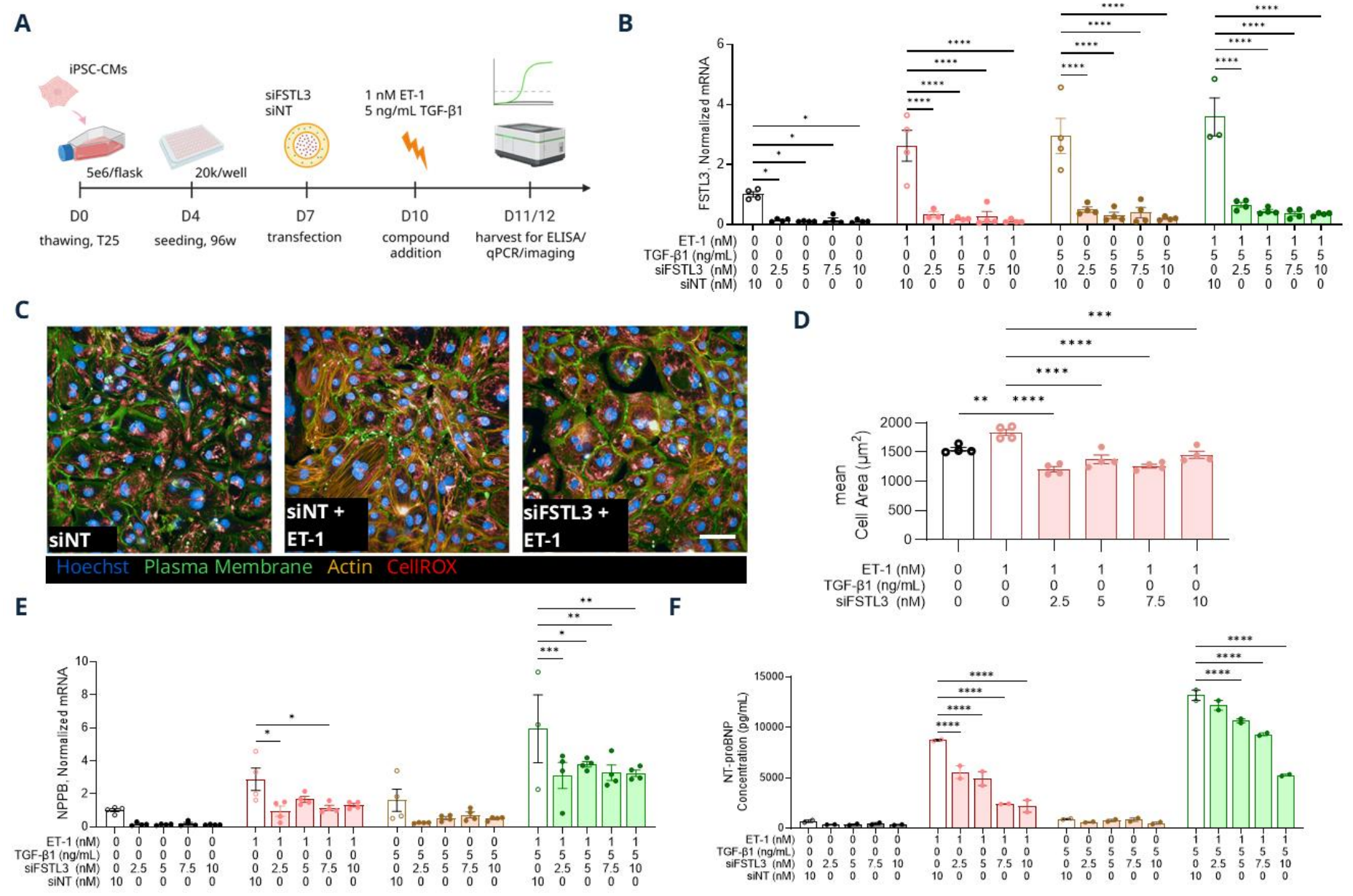
Attenuation of iPSC-CM hypertrophy by FSTL3 siRNA-mediated knockdown in 2D *in vitro* culture. **A**. Experimental design and timeline, in which iPSC-CMs were replated from T25 flasks into 96-well plates on day 4, and transfected on day 7 with either a non-targeting control siRNA pool (siNT) or an siRNA pool directed against FSTL3 (siFSTL3). Hypertrophic stimuli were added on day 10, and cells were harvested on day 11/12 for ELISA, RT-qPCR and imaging. **B**. RT-qPCR quantification of *FSTL3* mRNA in vehicle, ET-1, TGF-β1, and ET-1 + TGF-β1 treated iPSC-CMs, transfected with nontargeting siRNA or an FSTL3 siRNA pool. Results are normalized to housekeeping genes by the ΔΔCT method. **C**. Representative high-content imaging of iPSC-CMs cultured under control conditions (siNT), following 24 hours ET-1 treatment (siNT + ET-1), and following 24 hours ET-1 treatment with FSTL3 knockdown (siFSTL3 + ET-1). Cells were stained for plasma membrane (green), actin (orange), cellROX (red) and nuclei (blue) (Scale bars = 50 μm). **D**. Quantification of mean cell area (µm^2^) per well in non-targeting control (black), ET-1 treated (red), and ET-1 treated iPSC-CMs following FSTL3 knockdown at varied siRNA concentration. **E**. RT-qPCR results of *NPPB* gene expression in vehicle, ET-1 (red), TGF-β1 (orange) and ET-1 + TGF-β1 (green) treated iPSC-CMs, comparing 10 nM siNT (open dots) and 2.5-10nM siFSTL3 (filled dots) transfection. *Results are normalized to the geometric mean of two housekeeping genes (RPLP0, B2M) by the ΔΔCT method*. **F**. Secreted NT-proBNP concentration (pg/mL) in conditioned media of vehicle, ET-1, TGF-β1, and ET-1 + TGF-β1 treated iPSC-CMs, comparing siNT (open dots) and siFSTL3 (filled dots) at varied siRNA concentrations. *Statistical significance was determined by one-way ANOVA and unpaired t-test. Data represented as mean ± SEM; *p<0*.*05, **p<0*.*01, ***p<0*.*001, ****p<0*.*0001 by one-way ANOVA w/ Dunnett’s post-hoc*.

We next tested whether FSTL3 knockdown altered the hypertrophic response to ET-1. In cells transfected with a nontargeting control pool, ET-1 increased iPSC-CM area after 24 hours treatment. FSTL3 knockdown significantly blunted this ET-1-induced cell enlargement (**Figure 3C-D), i**ndicating that FSTL3 contributes to the hypertrophic growth response downstream of ET-1 stimulation.

FSTL3 knockdown also reduced ET-1 and combo induced activation of the BNP stress-marker response. NPPB induction was reduced by 54% and 45% at 10nM, relative to ET-1 and combo-treated cells transfected with nontargeting control respectively (**Figure 3E**). Consistent with the transcript-level response, secreted NT-proBNP was also attenuated by FSTL3 knockdown (**Figure 3F**). Together, these findings identify FSTL3 as a functional mediator of ET-1-induced hypertrophy and natriuretic peptide activation in iPSC-CMs.

### Effect of Stimuli on Cardiac Spheroid Morphology, Physiological Responses and Protein Secretion

To extend the 2D findings into a more physiologically relevant three-dimensional context, we generated cardiac spheroids by co-culturing iPSC-derived cardiomyocytes (70%) with human ventricular cardiac fibroblasts (NHCF-Vs, 30%) and maintained them in culture for 14 days before hypertrophic stimuli treatment. The spheroids were then exposed for 48 hours to the same five stimuli used in 2D (ET-1, PE, NOR, IGF-1, and TGF-β1) at matched concentrations, together with a vehicle control and a combined ET-1 + TGF-β1 group (combo) (**Figure 4A**). Immunocytochemical staining with anti-α-actinin and anti-vimentin antibodies confirmed the presence of cardiomyocytes and fibroblasts, respectively. Nuclei were counterstained with Hoechst. Stimulus-dependent cell-type morphological changes in cardiac spheroids were observed among the stimuli. The known pro-fibrotic stimuli TGF-β1 and the combination of TGF-β1 + ET-1 indicated an evident qualitative upregulation of vimentin staining intensity (**Figure 4B**). This was reflected quantitatively with the vimentin and alpha-actinin ratio of the mean intensity per condition showing 50% and 30% increase respectively. Surprisingly, IGF-1 also showed a slight rise relative to control and ET-1, PE and NOR conditions (**Figure 4C**).

**Figure 4.**
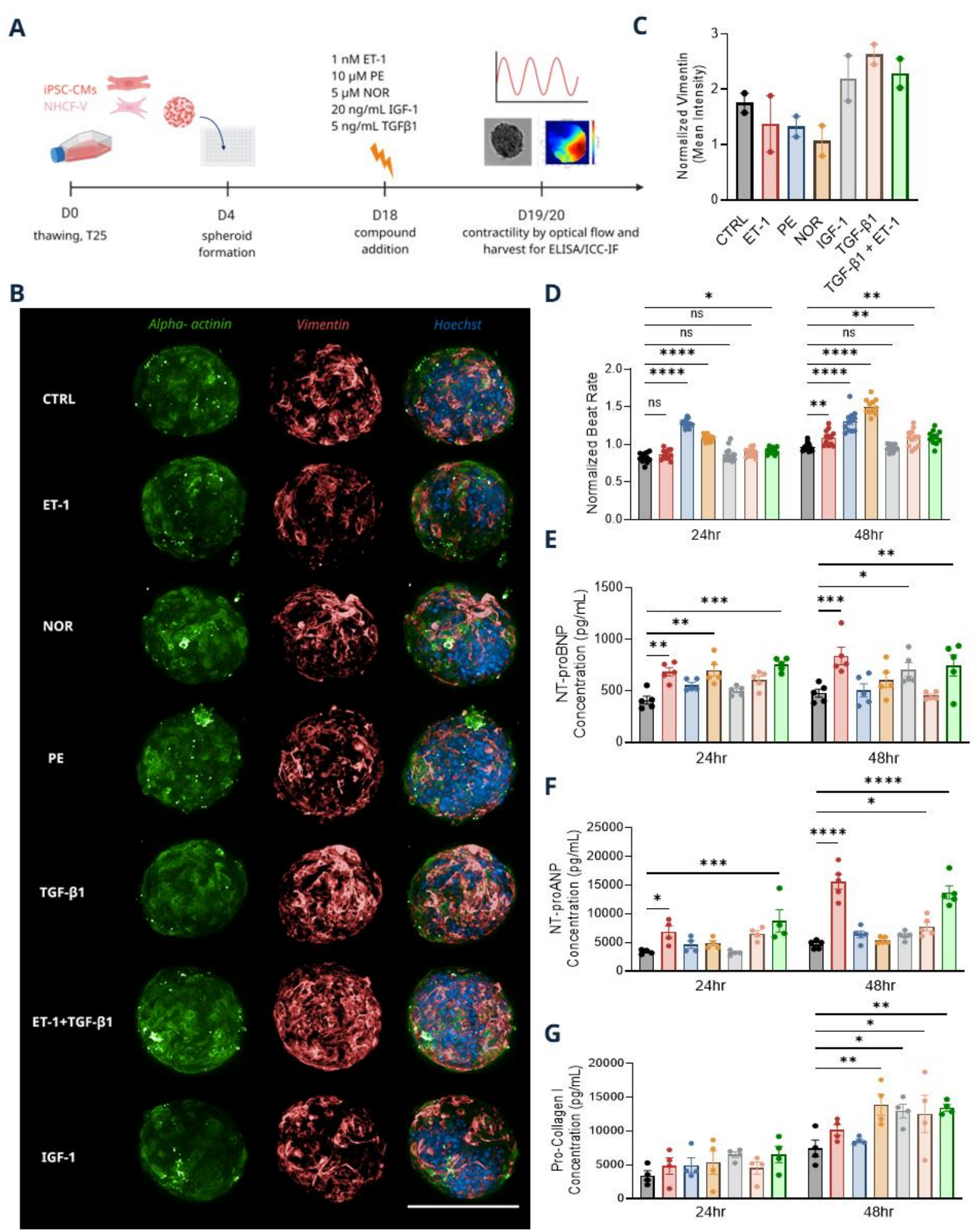
Stimulus-induced functional and structural remodeling of 3D cardiac spheroids. **A**. Schematic of the experimental design and timeline, in which cardiac spheroids were generated by aggregation of iPSC-CMs and human cardiac fibroblasts at day 4, and subjected 10 days later to hypertrophic stimulation. Spheroids were assessed at day 15/16 for contractility by optical flow and harvested at day 16 for ELISA and ICC-IF. **B**. Representative immunofluorescence images of 3D cardiac spheroids under control conditions and following 48-hour treatment with ET-1, NOR, PE, IGF-1, TGF-β1, ET-1 + TGF-β1 in combination. Spheroids were stained for α-actinin (green), vimentin (red) and Hoechst (blue) (Scale bar= 300 μm). **C**. Quantification of vimentin mean intensity in cardiac spheroids across treatment conditions, normalized to sarcomeric alpha-actinin fluorescence. **D**. Beat rate of cardiac spheroids as determined by optical flow analysis, across treatment conditions after 24 and 48-hour stimulation. Statistical significance is indicated by asterisks. **E**. Secreted NT-proBNP concentration (pg/mL) in conditioned media of cardiac spheroids at 24 and 48 hours after treatment with each stimulus. **F**. Secreted NT-proANP concentration (pg/mL) in conditioned media of cardiac spheroids at 24 and 48 hours after treatment with each stimulus. **G**. Pro-collagen I concentration (pg/mL) in conditioned media of cardiac spheroids at 24 and 48 hours after treatment with each stimulus. Legend colours apply across panels C–G: control (black), ET-1 (red), PE (blue), NOR (orange), IGF-1 (grey), TGF-β1 (pink) and TGF-β1 + ET-1 (green). *Statistical significance was determined by one-way ANOVA with Dunnett’s post-hoc test for panels D-G. Data represented as mean ± SEM; *p<0*.*05, **p<0*.*01, ***p<0*.*001, ****p<0*.*0001*.

Optical flow analysis performed on video acquisitions of spheroid contraction revealed stimulus-dependent increases in spontaneous beat rate after both 24 and 48 hours. For both times the responses had a highly similar pattern, with no significant changes. NOR and PE, both adrenergic agonists, showed visibly and quantitatively more pronounced positive chronotropy than other treatments having a 55% and 35% increase, respectively, relative to the control group after 48 hours of treatment. Notably, ET-1, TGF-β1 and the combo indicated a significant but more moderate response of 13 %, 12% and 13% at 48 hours. Finally, IGF-1 did not produce any alterations in beat rate after its stimulation at either 24 or 48 hours. (**Figure 4D)**.

To confirm the early hypertrophic and fibrotic phenotype observed in both the morphological and physiological read-outs, protein biomarker and collagen secretion were measured at two different time points through the stimulation (24 and 48 hours) by ELISA assay. NT-proBNP secretion was significantly elevated by ET-1, NOR, and combo treatment relative to control. After a second 24-hour stimulation period, ET-1 and combo-elicited NT-proBNP secretion remained stable, while the effects of NOR were no longer evident at 48 hours. Notably, NT-proBNP protein secretion after IGF-1 stimulation was also slightly elevated at this timepoint (**Figure 4E**). Unsurprisingly, ET-1 and the combo had a similar robust response to NT-pro ANP protein secretion at both 24 and 48 hours, with a 3.33-fold and 2.94-fold increase relative to controls at the latter timepoint. For the rest of the stimuli, there were no significant differences, except for TGF-β1 with a small uptick at 48 hours (**Figure 4F**). Interestingly, pro-collagen secretion was higher across all treatments after 48 hours of stimulation. Pro-collagen secretion after TGF-β1 and the combo further confirmed the fibroblast activation previously observed with immunochemistry having a 1.69 and 1.8-fold increases, respectively. Importantly, NOR and IGF-1 also provoked a slight but still significant increase in pro-collagen secretion after 48 hours. (**Figure 4G**). Taken together, these data confirm that hypertrophic and fibrotic read-outs diverge between stimuli, with natriuretic peptide secretion reproducing the pattern observed in 2D and pro-collagen release representing a later, broader response across multiple stimuli.

## Discussion

In this study, we established complementary 2D iPSC-CM and 3D CM–fibroblast spheroid models to compare hypertrophic responses across adrenergic, endothelin, growth-factor, and profibrotic stimuli. Although all stimuli increased cell size, the accompanying stress-marker, sarcomeric, oxidative, transcriptomic, secretory, and fibroblast-associated readouts were stimulus-dependent.

Between the five stimuli tested, ET-1 was the most robust at producing the most complete pathological stress-like phenotype *in vitro*. What distinguished ET-1 from other stimuli was its robust induction of intracellular ROS and robust natriuretic peptide induction at both the transcriptional and protein levels. The increase in sarcomere alignment was accompanied by upregulation of MYLK and ACTA1, indicative of a fetal/stress-associated actin program and possible changes in contractile regulation [9, 38, 39]. In contrast, PE and NOR produced similar increases to sarcomere alignment, but in the absence of robust upregulation or secretion of natriuretic peptides or shifts to myofilament gene expression. This suggests that perhaps it could be post-translational signaling driving sarcomere organization by these agonists. TGF-β1 produced a transcriptional program in cardiomyocytes distinct from ET-1 and the adrenergic stimuli, with enrichment for TGF-β/activin and ECM organization genes. This result was consistent with the established biological role of TGF-β1 in cardiac remodeling and fibrosis via Smad-dependent and non-canonical pathways, yet it was surprising as these pathways and functions are more canonically described in cardiac fibroblasts. [20, 40, 41]. It is therefore not known whether these gene expression changes are reflective of true disease biology or are merely an *in vitro* artefact. The near absence of significant DEGs after IGF-1 stimulation is consistent with the hypothesis that IGF-1 acts through PI3K–AKT–mTOR and other post-transcriptional or phosphoprotein-level mechanisms rather than through acute activation of a stress-marker transcriptional program [3, 5]. Because IGF-1 has also been used as one component of maturation-promoting media in 3D iPSC-CM systems, maturation-like effects cannot be excluded without additional structural, electrophysiological, metabolic, or maturation-marker readouts [42, 43].

We selected FSTL3 for functional validation by siRNA-mediated knockdown, as it was upregulated by both TGF-β1 and ET-1 despite their distinct effects on the transcriptome. This was a notable finding, given the established role of FSTL3 in cardiomyocyte stress signaling and fibroblast-mediated ECM remodeling downstream to activin receptor signaling [37, 44-46]. Combined stimulation with TGF-β1 and ET-1 further increased FSTL3 expression, suggesting that its transcription may be regulated by multiple pathways. Moreover, FSTL3 knockdown in 2D revealed an attenuation to ET-1-induced cell enlargement and NT-proBNP, confirming its role in cardiomyocyte stress-mediated hypertrophy described by the literature, while highlighting multiple pathological upstream drivers. FSTL3 also has value as a heart failure biomarker. In patient cohorts, FSTL3 levels were elevated in the myocardium of heart failure patients and positively correlated to ACTA1 and BNP as recapitulated by ET-1 *in vitro* [46, 47]. Additionally, circulating FSTL3 was 2-fold higher in patients with acute heart failure than in healthy age-matched controls, with high FSTL3 levels associated with incident heart failure in longitudinal heart failure cohorts [48, 49].

Expanding upon the findings from 2D monoculture, we evaluated the impact of each stimulus on cardiomyocyte and fibroblast function in a 3D spheroid model, which additionally incorporated primary human cardiac fibroblasts. The inclusion of fibroblasts is important because cardiac hypertrophy and fibrosis are multicellular processes in which fibroblasts and the ECM they produce provide structural, mechanical, and paracrine cues that influence cardiomyocyte behavior [50]. In this model, chronotropy could also be measured and the positive effects of both adrenergic agonists became evident as spheroid beat rate increased. Similarly, vimentin intensity and procollagen secretion could distinguish the pro-fibrotic effects of TGF-β1 and the combination together with ET-1 on fibroblasts, which is useful as cardiac hypertrophy is a multicellular process. We further evaluated whether 2D read outs translated into this 3D model. ET-1 increased NT-proBNP secretion in both formats, while the spheroid experiments also demonstrated increased NT-proANP secretion following ET-1 treatment, both alone and in combination with TGF-β1. This response was not evident in 2D but emerged in the 3D model, which could reflect paracrine crosstalk with ECM/fibroblasts that is otherwise absent in cardiomyocyte-only cultures, or additional cardiomyocyte maturation as a function of the 3D environment [50]. These are major advantages motivating the development of cardiac organoid disease models in the literature, where it has been shown that the fibrotic and tissue-level hypertrophic phenotypes of heart failure with preserved ejection fraction only emerge in the multicellular format [51, 52]. Simple 2D monocultures remain relevant to resolve the cardiomyocyte-intrinsic response, whereas spheroids make the non-myocyte and matrix-dependent components of remodeling decipherable. The two formats are therefore complementary rather than interchangeable, and understanding which responses are concordant and discordant is essential to selecting the right model for target validation.

Though we expect the 2D and 3D models to prove useful for target discovery and disease understanding, there are of course important limitations to highlight. First, the acute stimulation window of up to 48 hours may be more reflective of acute, compensatory hypertrophy, rather than chronic decompensated remodeling [7, 8, 53]. Second, iPSC-CMs remain relatively immature and express a fetal-like gene profile overall, which may obscure some critical fetal genes that re-activate upon cardiomyocyte stress [42, 54]. The models deployed here were reductionist, encompassing only cardiomyocyte gene expression changes in the case of the 2D monoculture, and even in the 3D spheroid models still excluding endothelial, vascular, or immune responses to the stimuli. Finally, RNAseq may miss critical alterations to protein phosphorylation that occur, particularly in the case of IGF-1 where no transcriptome changes were observed.

## Conclusion

Together, these findings show that hypertrophic enlargement of iPSC-CMs can arise through distinct stimulus-dependent cellular states. ET-1 provides a robust pathological cue eliciting broad shifts in cardiomyocyte state, TGF-β1 alone and in combination with ET-1 elicit profibrotic remodeling in spheroids, and FSTL3 emerges as a shared mediator linking CM hypertrophy and remodeling-associated signaling. iPSC-CMs can therefore support stimulus-specific disease modeling, biomarker discovery in both simple 2D and more complex multicellular formats, and, as exemplified by FSTL3 silencing, early testing of anti-hypertrophic interventions.

## Figures

**Figure S1.**
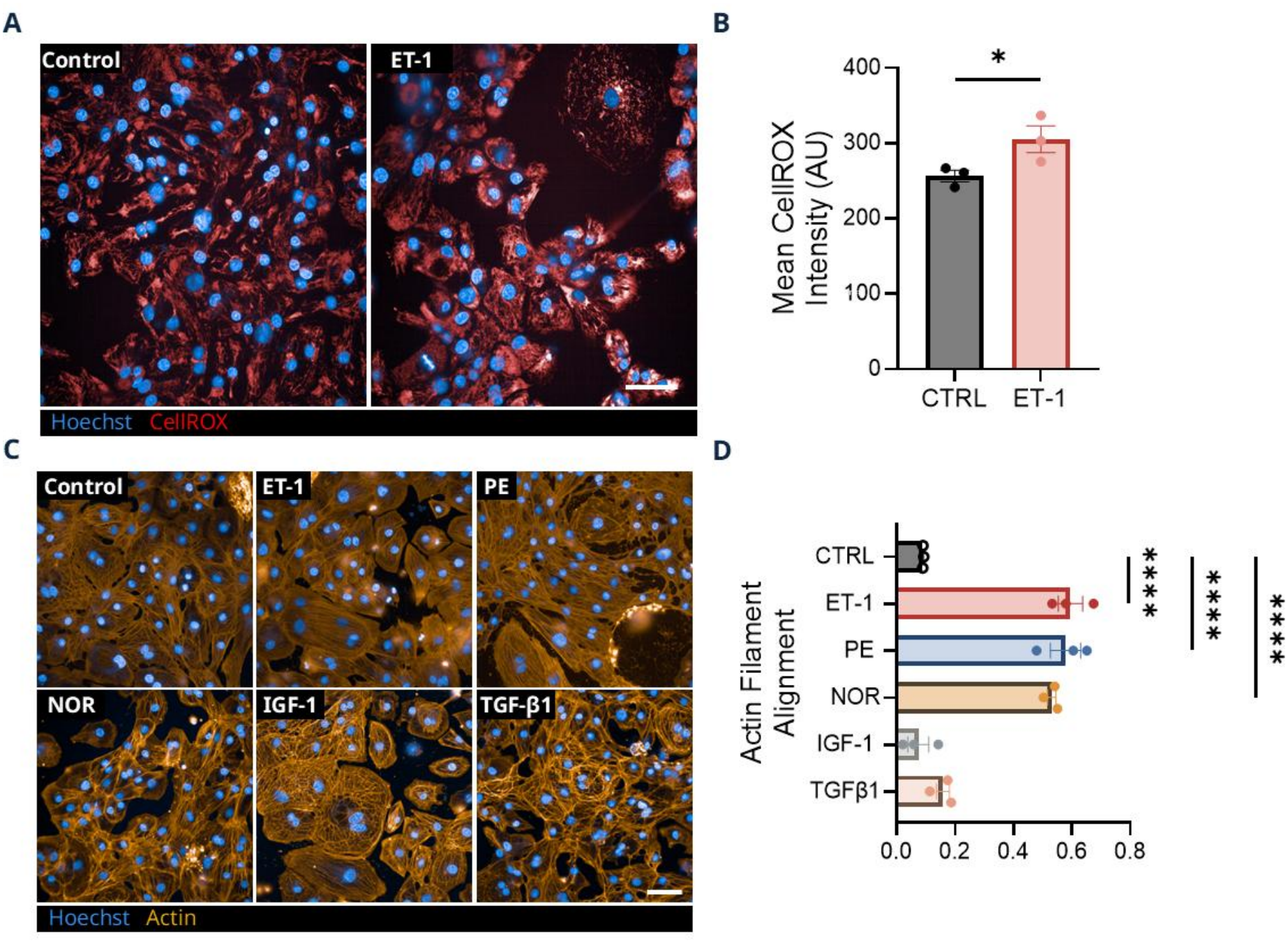
Stimulus-specific alterations to iPSC-CM sarcomere organization and CellROX intensity. **A**. Representative images from high-content live-cell imaging of iPSC-CMs stained using CellROX Deep Red Reagent (red) and hoechst (blue) following treatment with ET-1 for 48 hours (Scale bars= 50 μm). **B**. Quantification of mean CellROX intensity per well after 48 hours ET-1 treatment (n=3 experiments). **C**. Representative images from high-content live-cell imaging of iPSC-CMs stained for actin filaments (orange) and nuclei (blue) following 48 hours treatment with the five stimuli as in **Figure 1** (Scale bars= 50 μm). **D**. Quantification of mean actin filament alignment in 3 different ROI per well of at least 3 different technical replicates following 48 hours treatment with the five stimuli (n= 3 experiments). *Panel D: paired one-way ANOVA and Dunnett’s post-hoc; Panel B: paired t-test. Data represented as mean ± SEM; *p<0*.*05, **p<0*.*01, ***p<0*.*001, ****p<0*.*0001*.

**Figure S2.**
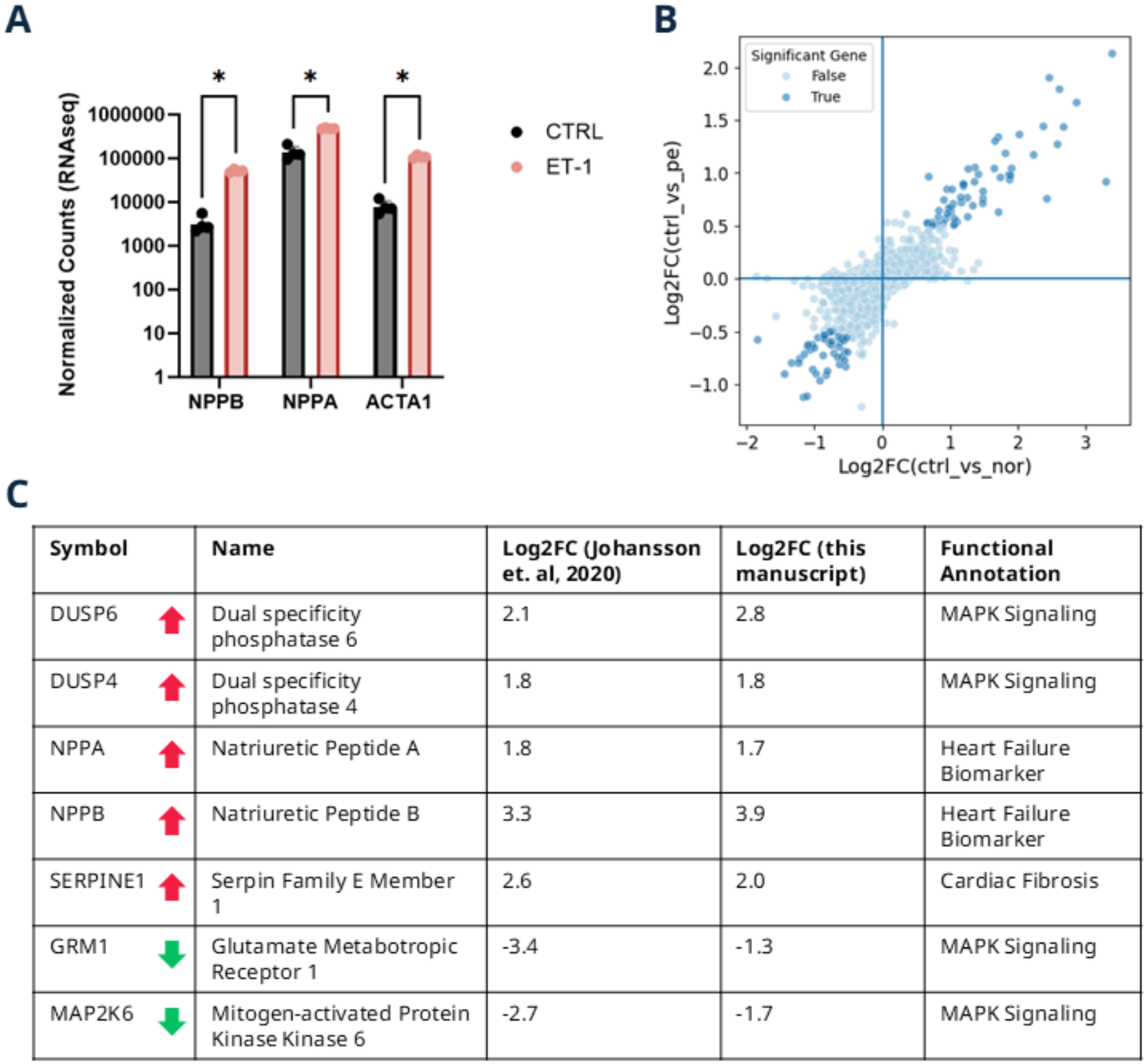
Transcriptomic validation of hypertrophic markers and stress-associated gene expression in iPSC-CMs following neurohumoral stimulation in 2D *in vitro* culture. **A**. Normalized RNA sequencing counts (log_10_ scale) of the hypertrophy-associated genes *NPPB, NPPA* and *ACTA1* in vehicle control and ET-1 treated iPSC-CMs for 24 hours (n=4 replicates/condition). **B**. Scatter plot comparing the log_2_ gene expression fold-changes between PE and NOR, each compared to vehicle control. Significant genes (dark blue) and non-significant genes (light blue) are indicated by the legend. **C**. Overlapping hypertrophy- and stress-associated DEGs between ET-1 treatment in Figure 2 and a previously published report [22] of ET-1 treated iPSC-CMs. Red and green arrows indicate up- and downregulation, respectively. *Statistical significance was determined by unpaired t-test. *Data represented as mean ± SEM; *p<0*.*05*.

